# An additive measure of genetic diversity

**DOI:** 10.64898/2026.12.18.775116

**Authors:** Carsten Wiuf

## Abstract

Hudson’s *F*_*ST*_ is a summary measure of genetic diversity among related populations, but also provides means to build a tree from pairwise *F*_*ST*_ distances. We suggest a modification of Hudson *F*_*ST*_, called the log-geometric *F*_*ST*_, where arithmetic averages in the definition of *F*_*ST*_ are replaced by geometric averages, followed by a log-transformation. The log-geometric *F*_*ST*_ is a tree-metric (additive on the tree). The same procedure applied to Nei’s *G*_*ST*_ (applied to pairs of populations) results interestingly in a scaled version of the log-geometric *F*_*ST*_ : 0.5·(log-geometric *F*_*ST*_) = (log-geometric *G*_*ST*_). Furthermore, a whole family of tree-metrics is defined, which in addition to the log-geometric measures include Nei’s standard genetic distance as well as the *f*_2_-statistics. The log-geometric *F*_*ST*_ is characterised within the family as the only tree-metric for which edge lengths depend on the drift coefficient on the edge alone, and not on ancestral heterozygosities. This allows the drift coefficient to be interpreted as a rate parameter independent of the allele frequency of the source population of the edge. The new measure might be used to test for migration and gene-flow between populations.

## 1 Introduction

In 1951, Sewell Wright defined *F*_*ST*_ as the correlation between two alleles drawn from the same subpopulation, relative to the total population [19, 7]. Which total population is meant has been interpreted differently, leading to different measures and estimators [4], see Figure 1. Hudson’s *F*_*ST*_ [5] takes it to be the most recent population ancestral to the two subpopulations compared. Nei’s *G*_*ST*_ [10] takes it to be the pooled present-day subpopulations, as does Slatkin’s coalescent *F*_*ST*_ [17]. Hudson’s *F*_*ST*_, computed empirically as a ratio of averages over loci, is generally recommended [2].

**Figure 1:**
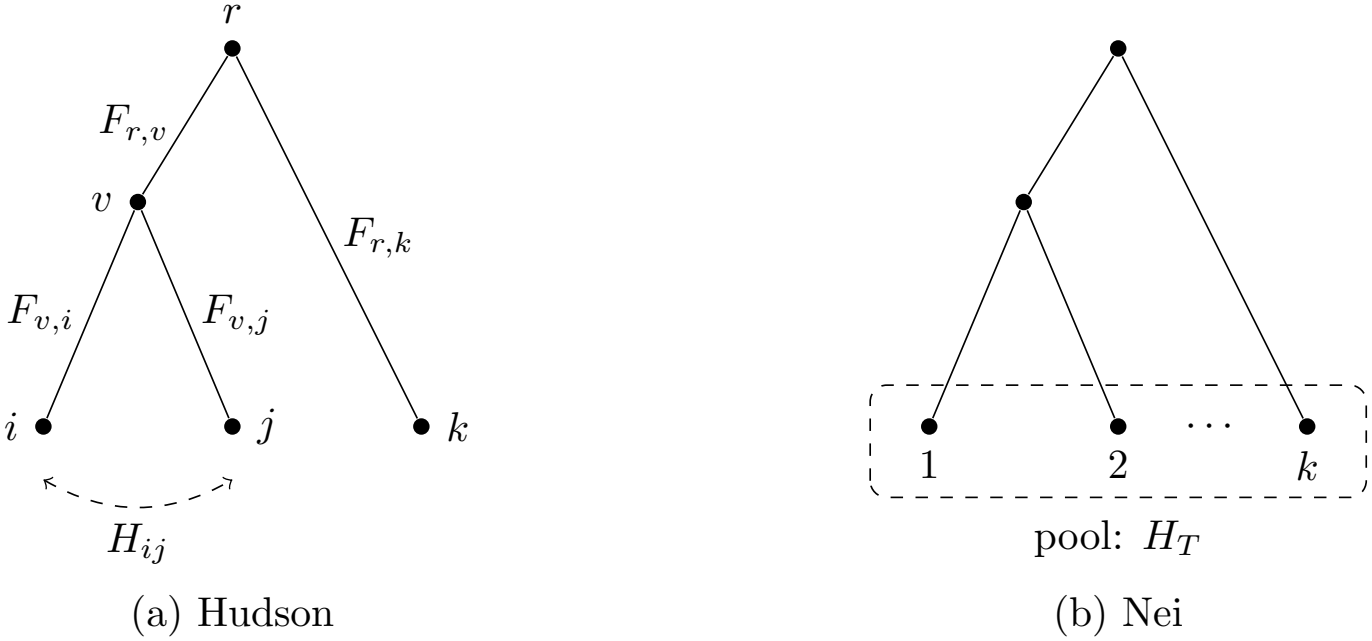
Reference populations. (a) Hudson’s *F*_*ST*_ for *i, j* compares heterozygosity in within-population pairs (*H*_*i*_, *H*_*j*_) with heterozygosity in between-population pairs (*H*_*ij*_). The empirical comparison only rests on data from population *i* and *j*, ignoring data from the remaining populations. (b) Nei’s *G*_*ST*_ compares heterozygosity in within-population pairs with heterozygosity in a random pair from the pooled present-day populations (*H*_*T*_). The two genes come from the same population with probability 1*/k*. For a pair *i, j* (taking *k* = 2), the pooled pair is a within-population pair with probability 1*/*2.

Under neutral evolution, Hudson’s *F*_*ST*_ for two populations is the arithmetic mean of their drifts in genetic diversity since the split of the two populations. Related quantities include population-specific *F*_*ST*_ [18], drift lengths from heterozygosity ratios in admixture graphs [6], trees with *F*_*ST*_ branch lengths [8], and − log(1 − *θ*) as a distance under equal drift [14].

We suggest redefining *F*_*ST*_ and *G*_*ST*_ in a unified way. Specifically, we suggest replacing the arithmetic mean in the definition of *F*_*ST*_ and *G*_*ST*_ with the geometric mean. If so done, *F*_*ST*_ and *G*_*ST*_ retain their essential properties such as being bounded between zero and one. If further log-transformed then we get two tree-metrics (additive metrics on trees), which we call the *log-geometric F*_*ST*_ and the *log-geometric G*_*ST*_ to distinguish them from their classical counterparts. Interestingly, and somewhat surprisingly, the log-geometric *G*_*ST*_ is a scaled version of the log-geometric *F*_*ST*_ . Thus, on the log-geometric scale, the two choices of Wright’s total population differ only by a constant factor.

Furthermore, we define a whole family of tree-metrics that includes the log-geometric measures and Nei’s standard genetic distance [9]. Nei’s standard genetic distance is defined similarly to the log-geometric *F*_*ST*_, but with gene identities in place of heterozygosities. Despite the similarity, the two metrics are not identical. The family further includes the *f*_2_-statistics [13, 6]. It is shown that within the family, the log-geometric *F*_*ST*_ is the only tree-metric for which edge lengths depend on the drift coefficient on the edge alone, and not on ancestral heterozygosities. In principle, this allows (a function of) the drift coefficient to be interpreted as a rate parameter independent of the allele frequency of the source population of the edge.

Both the log-geometric *F*_*ST*_ as well as Hudson’s *F*_*ST*_ can be estimated from the same heterozygosity estimates and thus are equally computationally available and tractable. However, the log-geometric *F*_*ST*_ is additive on trees (hence, a tree-metric) and linear in evolutionary time, whereas Hudson’s *F*_*ST*_ is a metric on trees, but not additive. Standard transformations applied to Hudson’s *F*_*ST*_ before tree building, such as *x* ↦ *x/*(1 − *x*) and *x* ↦ − log(1 − *x*), do not preserve the metric property. The log-geometric *G*_*ST*_ is half the log-geometric *F*_*ST*_, hence also a tree-metric.

In simulations, neighbour joining on estimated log-geometric *F*_*ST*_ infers the population topology correctly with increasing probability as the number of loci grows, whereas neighbour joining on Hudson’s *F*_*ST*_ might converge to a wrong topology as the number of loci grows. In general, the log-geometric *F*_*ST*_ can be estimated consistently from standard heterozygosity estimates. It has a bias of order 1*/L* for *L* loci, with an explicit leading term that can be estimated and corrected for.

## 2 Methods and results

### 2.1 Model and definitions

Loci are bi-allelic for notational convenience but not a necessary requirement [1], sites are neutral and polymorphic, no new mutations are introduced, and the populations are related by a tree of ancestral populations without migration [2]. Assume *k* ≥ 2 populations.

For population *i* descending from ancestral population *v* with allele frequency *p*_*v*_, we assume

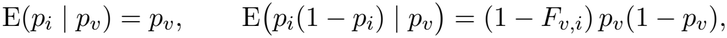

where *F*_*v,i*_ does not depend on *p*_*v*_, and branches evolve independently given their parent [2], see also Figure 1. The difference in (expected) heterozygosity between *i* and *v* is

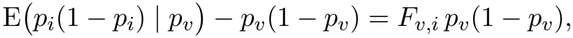

thus, *F*_*v,i*_ is the drift in genetic diversity from *v* to *i*. We refer to *F*_*v,i*_ as a drift coefficient. Generally, present-day populations are denoted *i, j*, …, ancestral populations *u, v*, …, and an edge connecting two populations (ancestral or not) *e* = (*u → v*).

Per locus let *H*_*i*_ = 2*p*_*i*_(1 − *p*_*i*_) and *H*_*ij*_ = *p*_*i*_(1 − *p*_*j*_) + *p*_*j*_(1 − *p*_*i*_). For populations *i, j* with most recent common ancestral population *v*, E(*H*_*ij*_) = E(*H*_*v*_), and hence

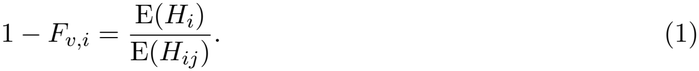

For inference and empirical calculation of *F*_*ST*_ -indices, the expectations are replaced by estimated quantities, see Section 2.6.

A *metric d* on the populations satisfies *d*_*ii*_ = 0, *d*_*ij*_ = *d*_*ji*_ ≥ 0 and the triangle inequality *d*_*ij*_ ≤ *d*_*ik*_ + *d*_*kj*_ (strictly, a pseudo-metric if *d*_*ij*_ = 0 for some *i* ≠*j*). A *tree-metric* is given by path lengths on a tree with non-negative edge lengths; equivalently, for any four populations the two largest of *d*_*ij*_ + *d*_*kl*_, *d*_*ik*_ + *d*_*jl*_, *d*_*il*_ + *d*_*jk*_ are equal (the four-point condition) [3]. A tree-metric is additive along the tree, whereas a metric need not be.

### 2.2 Hudson’s *F*_*ST*_

Hudson’s *F*_*ST*_ [5, 2] and its geometric counterpart *F* ^*g*^ are defined by

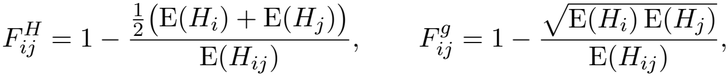

and the *log-geometric F*_*ST*_ by

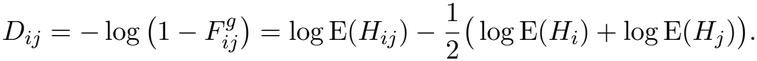

By (1), we have

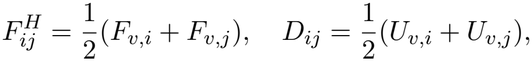

where *v* is the most recent common ancestral population of *i* and *j*, and *U*_*v,i*_ = − log(1 − *F*_*v,i*_). Since the geometric mean is at most the arithmetic mean, 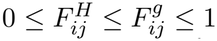, with 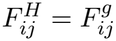 iff E(*H*_*i*_) = E(*H*_*j*_). Furthermore, *D*_*ij*_ ≥ 0, *D*_*ij*_ = 0 iff 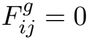, and *D*_*ij*_ = ∞ iff 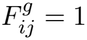.

#### Proposition 1.

*If v lies on the lineage from r to i, then* 1 − *F*_*r,i*_ = (1 − *F*_*r,v*_)(1 − *F*_*v,i*_) *[12]. Hence, U is additive along lineages, and D is a tree-metric with edge lengths*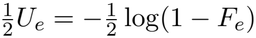.

The proof of Proposition 1 is in Appendix A1.1. In contrast, *F* ^*H*^ is a metric on trees (see Appendix A1.2), but not a tree-metric, and − log(1 − *F* ^*H*^) is not a metric; see Appendix A1.3 for examples.

#### Proposition 2

([14, 12]). *Under Wright–Fisher model with N*_*i*_(*t*) *gene copies in the population ancestral to i, t generations back*,

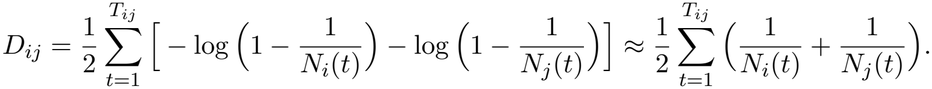

*For N*_*i*_(*t*) *≡ N for all i and t, D*_*ij*_ = −*T*_*ij*_ log(1 − 1*/N*) *≈ T*_*ij*_*/N is linear in T*_*ij*_ *(unbounded), whereas* 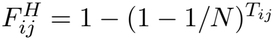 *saturates at one*.

### 2.3 Nei’s *G*_*ST*_

Nei’s *G*_*ST*_ for *k* ≥ 2 populations is

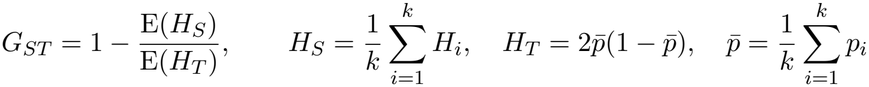

[10]. As we are interested in pairwise distances, we apply *G*_*ST*_ to each pair *i, j* with *k* = 2, using data from *i* and *j* only. Write the expected within, between and pooled population heterozygosities as arithmetic means,

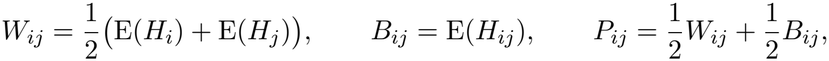

so that 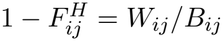 and 1 − *G*_*ij*_ = *W*_*ij*_*/P*_*ij*_, where *G* is Nei’s *G*_*ST*_ for *k* = 2. The geometric versions replace each arithmetic mean by the geometric mean with the same weights:

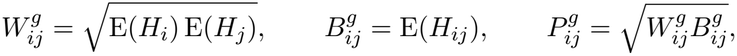

with 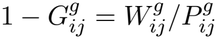. We call 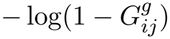 the *log-geometric G*_*ST*_ .

#### Proposition 3.

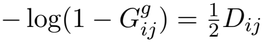. *Hence*, − log(1 − *G*^*g*^) *is a tree-metric*.

In contrast, *G* itself is not a metric (see Appendix A1.3). In fact, 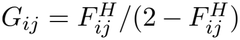, whereas 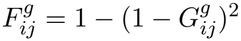.

### 2.4 *k* population summaries of genetic diversity

Versions of Hudson’s and Nei’s measures also summarise the genetic diversity of all *k* populations [5, 10]. There exist log-geometric versions too, defined as *F* ^*g*^, *G*^*g*^:

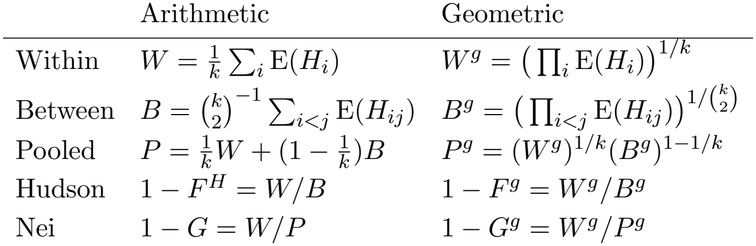

For *k* = 2 and populations *i, j*: 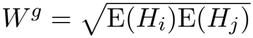, *B*^*g*^ = E(*H*_*ij*_), *P* ^*g*^ = (E(*H*_*i*_)E(*H*_*j*_))^1*/*4^E(*H*_*ij*_)^1*/*2^, and *W, B, P* reduce to the pairwise quantities of the previous section. For *k* ≥ 2, *F* ^*H*^ is Hudson’s *F*_*ST*_ and *G* is Nei’s *G*_*ST*_ .

#### Proposition 4.

*The following holds:*

*(i)*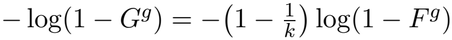.

*(ii)*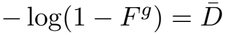, *the mean of D*_*ij*_ *over all pairs*.

On the log-geometric scale, Nei’s population measure is Hudson’s scaled by 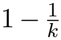, both for pairs and for all *k* populations jointly. Moreover, the log-geometric summary − log(1 − *F* ^*g*^) is the mean of the pairwise distances *D*_*ij*_ on an arbitrary tree, whereas the arithmetic summary *F*^*H*^ equals the mean of the pairwise 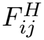 on a star tree only, but not in general; see Appendix A1.1 for the proof and Appendix A1.3 for an example.

### 2.5 A family of tree-metrics

For a node *v* of the tree (present-day or ancestral population), write *h*_*v*_ = E(*H*_*v*_). Along an edge *e* from *u* to *v, h*_*v*_ = (1 − *F*_*e*_)*h*_*u*_ by Proposition 1, and for present-day populations *i, j* with most recent common ancestral population *v*, E(*H*_*ij*_) = *h*_*v*_.

For a function *ψ* on (0, *h*_max_], with 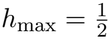 for bi-allelic loci, define

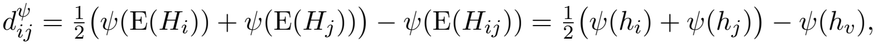

and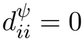.

#### Proposition 5.

*If ψ is non-increasing on* (0, *h*_max_], *then d*^*ψ*^ *is a tree-metric with edge lengths*

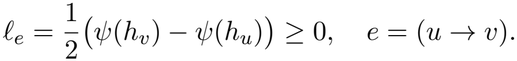

*The edge lengths depend only on the drift on the edge, that is, ℓ*_*e*_ = *ϕ*(*F*_*e*_) *for some function ϕ, for all trees and ancestral heterozygosities, if and only if ψ*(*h*) = −*c* log *h* + const *with c* ≥ 0, *in which case d* ^*ψ*^ = *c D*.

Three choices of *ψ* give known measures:

a. *ψ*(*h*) = −*h* gives the *f*_2_-statistic, 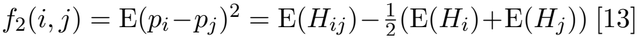, which for bi-allelic loci equals Nei’s minimum distance [11]. Edge lengths are 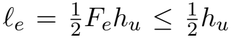, which depends on *h*_*u*_.
b. *ψ*(*h*) = log(1 − *h*) gives 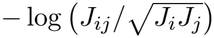 with *J* = 1 − E(*H*), the limit of Nei’s standard genetic distance as the number of loci grows [9]. Edge lengths are

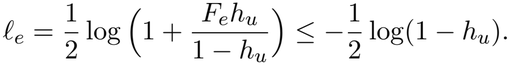

which depend on *h*_*u*_.
c. *ψ*(*h*) = − log *h* gives the log-geometric *F*_*ST*_, *D*, with edge lengths 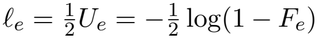, which only depends on the drift term *F*_*e*_.

Hence, in the limit of many loci, *f*_2_ and Nei’s standard genetic distance are tree-metrics under the model too, but only *D* measures the drift on each edge independently of the ancestral heterozygosity (that is, *h*_*u*_), which is what makes it linear in time. Hudson’s 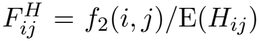 is not of the form in the proposition. The proof of Proposition 5 is in Appendix A1.1.

### 2.6 Estimators

Let *n*_*i*_ gene copies be sampled from population *i*, and let 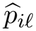 be the sample allele frequency at locus *ℓ* = 1, …, *L*. The standard estimators

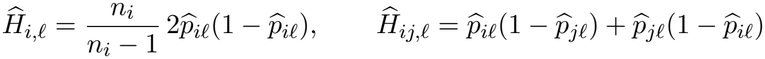

are unbiased for the locus-specific *H*_*i,ℓ*_ and *H*_*ij,ℓ*_ [12, 5, 2]. Let 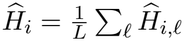 and 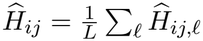. Then

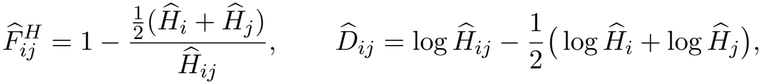

and

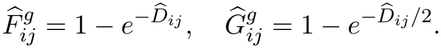

For unlinked loci, *Ĥ* _*i*_ *→* E(*H*_*i*_) and *Ĥ* _*ij*_ *→* E(*H*_*ij*_) as *L →* ∞ by the law of large numbers, so all estimators are consistent [2].

The per-locus estimators are unbiased, so bias arises only from the log transformation. Since 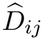 is a sum of functions of single averages, a second-order Taylor expansion has no covariance terms:

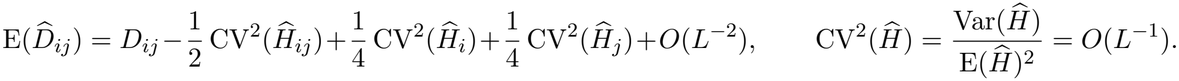

The leading term can be estimated by plugging in empirical coefficients of variation, e.g. from a jackknife over loci (or blocks of loci for linked data), and subtracted. The estimator 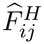 likewise has bias of order 1*/L*.

### 2.7 Topology reconstruction

The use of the log-geometric *F*_*ST*_ is illustrated in examples of topology reconstruction.

We applied neighbour joining (NJ) [16] to *F* ^*H*^, − log(1 − *F* ^*H*^) and *D*, and scored the recovered topology against the true topology by the Robinson–Foulds distance [15]. We used both exact values, computed from the expectations under the model, and estimates from data simulated under the Wright–Fisher model on the tree. Simulation details are given in the Appendix A1.4.

#### Simulation experiment 1

Consider the tree (((1, 2), 3), 4) with *v* = MRCA(1, 2) and *w* = MRCA(1, 2, 3). Population 2 has drifted substantially since its split from 1 (*F*_*v*,2_ *≈* 0.6). The internal edge from *w* to *v* carries little drift (*F*_*w,v*_ = 0.01), the edge from the root to *w* carries substantial drift (*F*_*r,w*_ *≈* 0.3), and populations 1, 3 and 4 have essentially not drifted since their splits. Because population 2 has drifted more than population 3, NJ on the exact *F* ^*H*^ joins 1 with 3, whereas NJ on the exact *D* returns the true tree. With estimates from *L* = 10^3^, 10^4^, 10^5^ simulated loci, NJ on 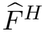 (estimated *F* ^*H*^) recovered the true topology in none of 100 replicates for all *L*, and NJ on 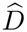 (estimated *D*) in 54%, 94% and 100%: with more data, 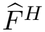 converges to the wrong topology.

#### Simulation experiment 2

Table 1 summarises inference on topologies with eight populations and edge-specific population sizes and durations, for details see Appendix A1.4. NJ on the exact *D* recovers the topology in all simulations, as additivity guarantees. NJ on the exact *F* ^*H*^ or − log(1 − *F* ^*H*^) fails for a fraction of the simulated trees; a fraction that grows as drift becomes more unequal across lineages.

**Table 1:** Fraction of correctly inferred topologies by NJ. Exact: NJ on expected values of each measure, 1000 simulated trees; Estimated: NJ on estimated values of each measure, number of loci *L* = 10^4^, number of sampled individuals from each of eight populations *n* = 20, 100 simulated trees.

| *N* per edge | Data | *F*<sup>*H*</sup> | − log(1 − *F*<sup>*H*</sup>) | *D* |
|---|---|---|---|---|
| 50–5000 | Exact | 0.41 | 0.41 | 1.00 |
|  | Estimated | 0.43 | 0.40 | 0.90 |
| 500–5000 | Exact | 0.93 | 0.97 | 1.00 |
|  | Estimated | 0.90 | 0.92 | 0.97 |
| 1000 | Exact | 0.98 | 0.99 | 1.00 |
|  | Estimated | 0.95 | 0.97 | 1.00 |

## 3 Discussion

Typical estimates of *F* ^*H*^ and *D* are built from the same estimators of heterozygosity and differ only in how the drifts of the two populations are combined: arithmetically, giving a bounded metric that is not additive, or geometrically on the log-scale, giving drift units that add along the tree and scale with split time. For tree building and for interpreting divergence in time, *D* is the natural choice. Additivity also gives a possibility to test for tree-likeness or lack of it. For four populations with split 12|34, additivity gives *D*_13_ + *D*_24_ = *D*_14_ + *D*_23_, and departures from this equality indicate migration, admixture or other deviations from the model, in the spirit of *f*_4_-statistics [13]. The popular *f*_2_-statistic [13, 6] is also a tree-metric and a scaled version of *F* ^*H*^: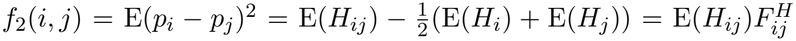, but not a scaled version of *D*.

Only *D* has edge lengths depending on the drift coefficients of the edges only, and not on ancestral heterozygosity.

## 5 Acknowledgement

This work was supported by a research grant (VIL78716) from Villum Fonden.

### Disclosure of AI use

The research design and ideas are mine. AI tools have been used to check and prove statements, directed by and with input from me. In addition, AI tools have been used to draft part of the text, correcting errors and performing simulation experiments.

## A1 Appendix

### A1.1 Proof of propositions

*Proof of Proposition 1*. From the first part, *U* is additive along lineages, so assigning edge *e* the length 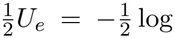 (1 − *F*_*e*_) ≥ 0 makes the path length between the leaves *i, j* through *v* = MRCA(*i, j*) equal to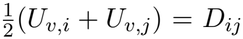. Path lengths on a tree with non-negative edge lengths form a tree-metric (strictly, it is a pseudo-metric if some path has length zero) [3].

*Proof of Proposition 4*. (i) Since log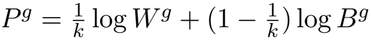, then

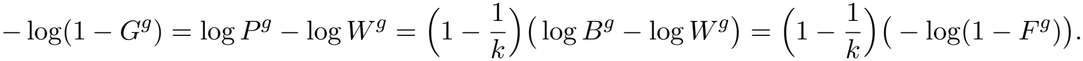

For *k* = 2 this gives 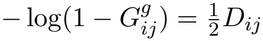.

(ii) Each population occurs in *k* − 1 of the 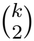 pairs, so

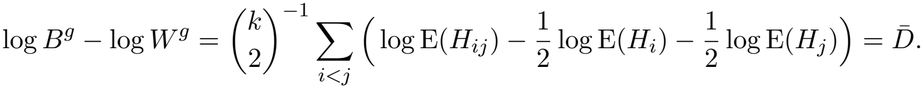

On a star tree with root *v*, E(*H*_*ij*_) = E(*H*_*v*_) for all pairs, so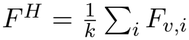, which is the mean of 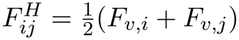 over pairs.

*Proof of Proposition 5*. Tree-metric. By *h*_*v*_ = (1 − *F*_*e*_)*h*_*u*_ ≤ *h*_*u*_ and monotonicity of *ψ, ℓ*_*e*_ ≥ 0. Along the lineage from *v* to *i* the edge lengths telescope to 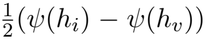, and likewise for *j*. They sum to 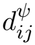. Path lengths on a tree with non-negative edge lengths form a tree-metric [3].

Characterisation. If *ψ* = −*c* log *h* + const, then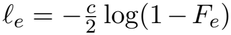. Conversely, suppose 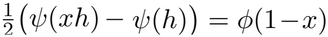 for all *h ∈* (0, *h*_max_] and *x ∈* (0, 1]. Taking *s, t* ≥ 0 give *ϕ*(1−*e* ^−(*s*+*t*)^) = *ϕ*(1−*e*^−*s*^)+ *ϕ*(1 − *e*^−*t*^), using that the terms are independent of *h*. Since *ϕ* is non-decreasing and *s* ↦ 1 − *e*^−*s*^ is non-decreasing, then the composition of the two is non-decreasing and by Cauchy’s functional equation, 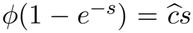, for some 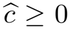. That is, 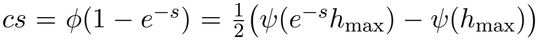, and taking *h* = *e*^−*s*^*h*_max_, the claim *ψ*(*h*) = −*c* log *h* + const follows.

#### A1.2 Proof that *F*^*H*^ is a metric

We prove the triangular inequality. Symmetry, non-negativity and 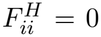 for all *i* are obvious. Any three leaves induce a rooted subtree ((*i, j*), *k*). Let *v* = MRCA(*i, j*), *r* = MRCA(*i, j, k*) and

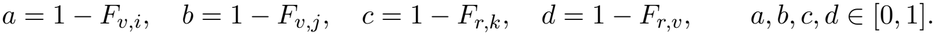

By Proposition 1, 1 − *F*_*r,i*_ = *da*, 1 − *F*_*r,j*_ = *db*, and

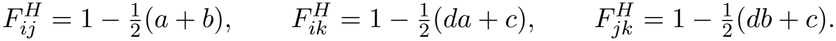

It follows that

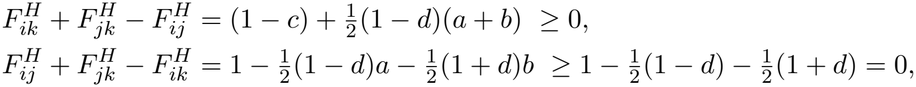

and the third inequality follows by exchanging *i, j*. With 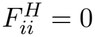 and symmetry, *F* ^*H*^ is a (pseudo-)metric. The first inequality is tight when *c* = 1 and (1 − *d*)(*a* + *b*) = 0, e.g. on a star tree (*d* = 1) with no drift on the edge to *k*.

#### A1.3 Examples

##### *F* ^*H*^ is not a tree-metric

Take the tree of simulation experiment 1, (((1, 2), 3), 4), with 1 −*F*_*v*,2_ = 0.4, 1 −*F*_*w,v*_ = 0.99, 1 −*F*_*r,w*_ = 0.7 and no other drift. Then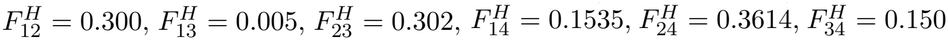, and the pair sums are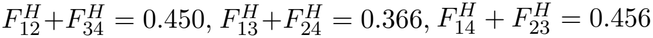. The two largest differ, so the four-point condition fails.

##### − log(1 − *F* ^*H*^) and *G* are not metrics

Take a star tree with *F*_*v,i*_ = *F*_*v,j*_ = 0.5 and *F*_*v,k*_ = 0, so 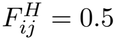 and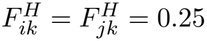. Then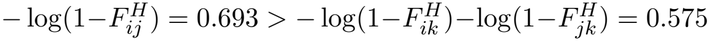, and *G*_*ij*_ = 0.333 *> G*_*ik*_ + *G*_*jk*_ = 0.286.

##### The arithmetic *k*-population summary is not the mean of pairwise values

Take ((1, 2), 3) with drift only on the edge above *v* = MRCA(1, 2), 1−*F*_*r,v*_ = 0.5. Then *F* ^*H*^ = 1*/*5, whereas 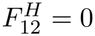 and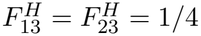, with mean 1*/*6.

#### A1.4 Simulation details

##### Drift and sampling

Each edge has size *N* (gene copies) and duration *T* (generations). Allele frequencies evolve by binomial Wright–Fisher sampling, *p ←* Bin(*N, p*)*/N*, independently on each edge given its parent, such that 1 −*F*_*e*_ = (1 − 1*/N*)^*T*^ . Root frequencies are i.i.d. Uniform(0.05, 0.95) over loci with no mutation. Each population is sampled with *n* = 20 gene copies, 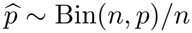, and 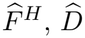 are ratio-of-sums estimators.

##### Simulation experiment 1

(((1, 2), 3), 4) with *N* = 100 for all four populations with *T* = 91 on the edge from *v* to population 2, *T* = 1 on the internal edge from *v* to *w, T* = 35 on the edge from *w* to the root, and *T* = 0 elsewhere. 100 replicates per value of *L*.

##### Simulation experiment 2

Random Yule topologies with 8 leaves. Each non-root edge has *T* uniform on *{*5, …, 149*}* and *N* log-uniform on the stated range (or fixed). Exact expected values from parameters, estimated values computed from 100 trees.

##### Scoring

Standard NJ [16]; Robinson–Foulds distance between unrooted topologies [15]; a topology counts as recovered if the distance is 0. The code is available on request (file name: `fst_nj_sim.py`).

## References

[1] David J. Balding and Richard A. Nichols. A method for quantifying differentiation between populations at multi-allelic loci and its implications for investigating identity and paternity. Genetica, 96:3–12, 1995.

[2] Gaurav Bhatia, Nick Patterson, Sriram Sankararaman, and Alkes L. Price. Estimating and interpreting FST : the impact of rare variants. Genome Research, 23:1514–1521, 2013.

[3] Peter Buneman. A note on the metric properties of trees. Journal of Combinatorial Theory, Series B, 17:48–50, 1974.

[4] Kent E. Holsinger and Bruce S. Weir. Genetics in geographically structured populations: defining, estimating and interpreting FST . Nature Reviews Genetics, 10:639–650, 2009.

[5] Richard R. Hudson, Montgomery Slatkin, and W. P. Maddison. Estimation of levels of gene flow from DNA sequence data. Genetics, 132:583–589, 1992.

[6] Mark Lipson, Po-Ru Loh, Alex Levin, David Reich, Nick Patterson, and Bonnie Berger. Efficient moment-based inference of admixture parameters and sources of gene flow. Molecular Biology and Evolution, 30:1788–1802, 2013.

[7] Gustave Malécot. Les mathématiques de l’hérédité. Masson, Paris, 1948.

[8] Tristan Mary-Huard and David Balding. Fast and accurate joint inference of coancestry parameters for populations and/or individuals. PLoS Genetics, 19:e1010054, 2023.

[9] Masatoshi Nei. Genetic distance between populations. The American Naturalist, 106:283–292, 1972.

[10] Masatoshi Nei. Analysis of gene diversity in subdivided populations. Proceedings of the National Academy of Sciences USA, 70:3321–3323, 1973.

[11] Masatoshi Nei. The theory and estimation of genetic distance. In N. E. Morton, editor, Genetic Structure of Populations, pages 45–54. University Press of Hawaii, Honolulu, 1973.

[12] Masatoshi Nei. Molecular Evolutionary Genetics. Columbia University Press, New York, 1987.

[13] Nick Patterson, Priya Moorjani, Yontao Luo, Swapan Mallick, Nadin Rohland, Yiping Zhan, Teri Genschoreck, Teresa Webster, and David Reich. Ancient admixture in human history. Genetics, 192:1065–1093, 2012.

[14] John Reynolds, B. S. Weir, and C. Clark Cockerham. Estimation of the coancestry coefficient: basis for a short-term genetic distance. Genetics, 105:767–779, 1983.

[15] D. F. Robinson and L. R. Foulds. Comparison of phylogenetic trees. Mathematical Biosciences, 53:131–147, 1981.

[16] Naruya Saitou and Masatoshi Nei. The neighbor-joining method: a new method for reconstructing phylogenetic trees. Molecular Biology and Evolution, 4:406–425, 1987.

[17] Montgomery Slatkin. Inbreeding coefficients and coalescence times. Genetical Research, 58:167–175, 1991.

[18] Bruce S. Weir and Jérôme Goudet. A unified characterization of population structure and relatedness. Genetics, 206:2085–2103, 2017.

[19] Sewall Wright. The genetical structure of populations. Annals of Eugenics, 15:323–354, 1951.

